# Plasma-generated N₂O₅ promotes rice seed germination and alters protein modification and turnover

**DOI:** 10.64898/2026.12.23.776320

**Authors:** Keriman Sekerci, Nahoko Higashitani, Shota Sasaki, Fumie Nakashima, Takahiro Shibata, Emi Mishiro-Sato, Kazuya Ishikawa, Taiyo Nagamatsu, Kenji Ishikawa, Shinichi Sato, Toshiro Kaneko, Atsushi Higashitani

**Affiliations:** Graduate School of Life Sciences, Tohoku University; Graduate School of Engineering, Tohoku University; Graduate School of Bioagricultural Sciences, Nagoya University; Institute of Transformative Bio-Molecules (WPI-ITbM), Nagoya University; Center for low-temperature plasma sciences (cLPS), International Center for Research and Education in Agriculture (ICREA) of Nagoya UniversityNagoya University; College of Life Sciences, Ritsumeikan University; Frontier Research Institute for Interdisciplinary Sciences, Tohoku University

**Keywords:** Dinitrogen pentoxide (N_2_O_5_), Seed germination, Post translational modification, Nitration, *S-*nitrosylation, Deacetylation, Ubiquitination, Storage proteins, GLB63, *Oryza sativa*

## Abstract

Complex mixtures of plasma-generated reactive species obscure their individual contributions to seed germination and the associated molecular responses. We investigated the effects of plasma-generated dinitrogen pentoxide (N₂O₅) gas on rice seed germination, early seedling growth, and protein post-translational modifications. N₂O₅ exposure significantly promoted germination, particularly at low temperatures, and enhanced early root growth, whereas ozone exposure produced no comparable germination response. Dry seeds showed increased protein tyrosine nitration, and proteomic analysis identified nitration, nitrosation, and S-nitrosylation of storage and other proteins. During imbibition, N₂O₅-treated seeds showed an earlier decline in storage-protein acetylation signals and a slightly greater increase in protein ubiquitination than controls. In vitro, N₂O₅ exposure caused a slight upward electrophoretic shift of purified recombinant rice ABI5, a negative regulator of germination. Bovine serum albumin assays showed stronger nitration and nitrosylation with the N₂O₅ system than with the other reactive-species treatments tested. These findings suggest that protein modifications established in dry seeds, and subsequent changes in protein modification and turnover during imbibition, may contribute to enhanced germination and early growth. N₂O₅-based seed treatment merits further evaluation for early-spring direct seeding of rice.

**Highlight:** Plasma-generated N₂O₅ promotes rice seed germination, particularly at low temperatures, and induces protein modifications in dry seeds, followed by altered acetylation and ubiquitination signals during imbibition.

**Graphical abstracts:** 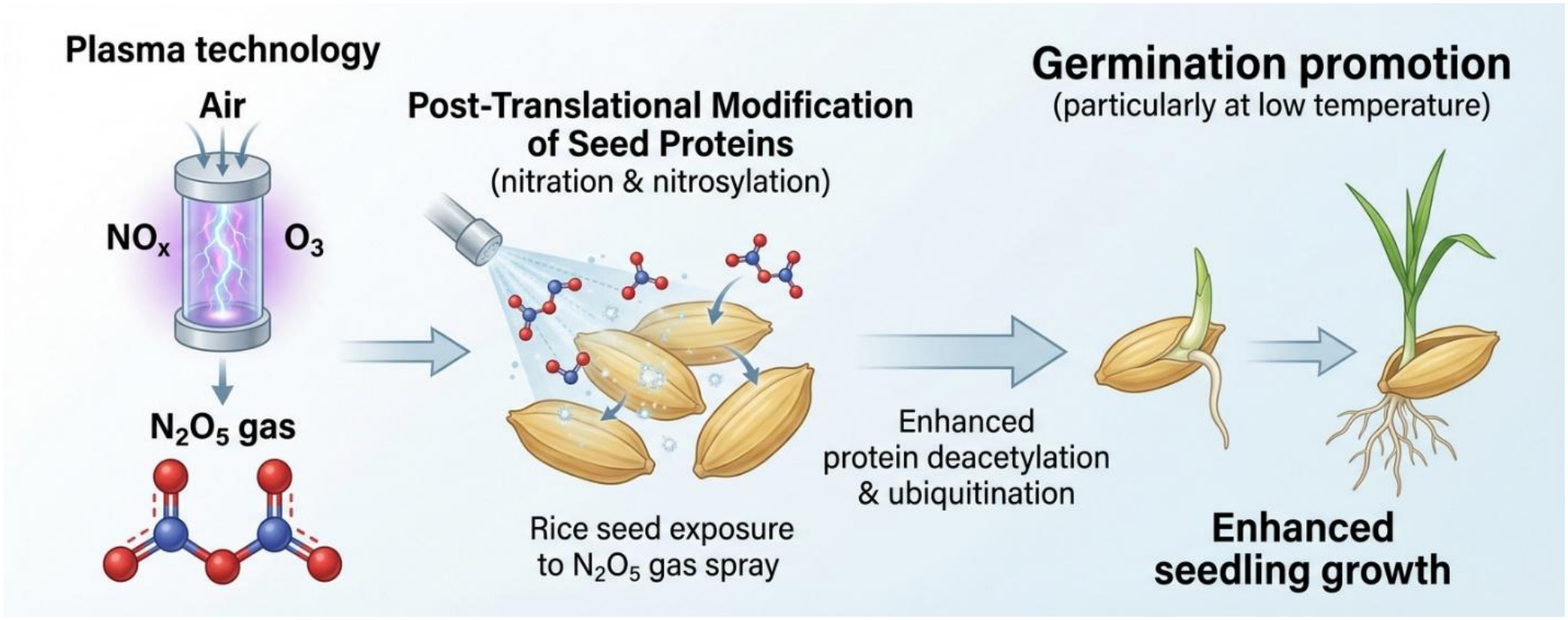

## Introduction

Non-thermal atmospheric-pressure plasma, commonly referred to as cold atmospheric plasma, has attracted increasing interest as a tool for seed treatment. Under appropriate conditions, plasma treatment can promote germination and early seedling growth through a combination of physical and biochemical effects. Changes in seed-coat morphology and surface chemistry can increase wettability and facilitate water uptake, whereas plasma-generated reactive oxygen and nitrogen species (RONS) may influence redox homeostasis, enzyme activity, and hormonal regulation, including pathways involving gibberellins (GAs) and abscisic acid (ABA) (Starič et al., 2020; Attri et al., 2021; Grainge et al., 2022).

However, treatment efficacy varies with the discharge configuration, feed-gas composition, power, exposure duration, temperature, and humidity, as well as seed species and physiological state.

Depending on these conditions, plasma treatment can enhance germination or impair seed performance; oxidative injury and DNA damage have also been reported under some treatment conditions (Starič et al., 2020; Peťková et al., 2021). This variability complicates the development of reproducible treatment protocols and the interpretation of the underlying mechanisms. Moreover, plasma treatments expose seeds to multiple reactive species and, in direct-treatment systems, additional physical factors, making the contributions of individual components difficult to resolve.

Examining the effects of plasma-generated gases with well-characterized compositions is therefore important for identifying the chemical components and molecular processes responsible for seed responses.

Recent advances in atmospheric-pressure air-plasma technology have enabled the selective production of gaseous dinitrogen pentoxide (N₂O₅) using air and electricity (Sasaki et al., 2021). N₂O₅ is an oxidizing and nitrating compound, and the nitrating activity of plasma-generated N₂O₅ gas has been demonstrated using tyrosine (Sasaki et al., 2021). N₂O₅ also reacts with water to form nitric acid, providing nitrate that plants can utilize as a nitrogen source (Yamanashi et al., 2024; Takeshi et al., 2024; Kaneko et al., 2026). Beyond its nutritional potential, exposure to N₂O₅ gas activates defense-related signaling and enhances resistance to certain pathogens in Arabidopsis thaliana (Tsukidate et al., 2022). It also induces local and systemic Ca²⁺ signaling in Arabidopsis and alters secondary-metabolite profiles in sweet basil (*Ocimum basilicum* L.) (Sasaki et al., 2025; Tateishi et al., 2024). These findings demonstrate the biological activity of this gas-treatment system, but its effects on dry seeds and the molecular processes underlying subsequent germination remain insufficiently understood.

Protein post-translational modifications (PTMs) provide a plausible link between exposure to reactive nitrogen species and changes in seed physiology. Tyrosine nitration and *S*-nitrosylation can regulate protein activity, stability, and signaling in plants (Begara-Morales et al., 2016). Acetylation and ubiquitination provide additional mechanisms for regulating protein function and turnover, potentially linking changes in seed protein modification to reserve mobilization and germination-associated signaling (Choudhary et al., 2014; Drazic et al., 2016; Rajjou et al., 2012). Of particular relevance, *S*-nitrosylation of the ABA-responsive transcription factor ABSCISIC ACID INSENSITIVE 5 (ABI5) at Cys153 promotes its proteasome-dependent degradation in Arabidopsis, thereby facilitating seed germination and seedling growth (Albertos et al., 2015). These observations motivate investigation of whether modifications established in dry seeds following N₂O₅ exposure are associated with subsequent changes in protein regulation and germination after imbibition.

Here, we investigated the effects of plasma-generated N₂O₅ gas on rice (*Oryza sativa* L.) seed germination and early seedling root growth, with particular attention to exposure duration and germination responses at different temperatures. Mature, dry seeds were exposed to the gas before imbibition, and seed protein modifications and abundance were examined before and after water uptake. Analyses included nitration, nitrosation, and *S*-nitrosylation, together with changes in acetylation signals, protein polyubiquitination, and storage-protein abundance, with particular attention to GLB63 and Cupincin. Complementary in vitro assays using purified recombinant rice ABI5 and bovine serum albumin were performed to assess the effects of the gas treatment on protein electrophoretic behavior and chemical modification. By integrating physiological and biochemical analyses, we aimed to characterize treatment-associated protein changes before and after imbibition and assess their potential relationship to enhanced germination and early seedling growth.

## Materials and Methods

### Exposure of rice seeds to plasma-generated reactive gases and assessment of germination

N₂O₅ gas (approximately 230 ppm; delivery rate, 0.32 µmol s⁻¹), O₃ gas (approximately 770 ppm; delivery rate, 1.1 µmol s⁻¹), and NO_x_ gas (NO: approximately 350 ppm; delivery rate, 0.49 µmol s⁻¹, NO₂: approximately 100 ppm; delivery rate, 0.14 µmol s⁻¹) were generated at high purity using an air-plasma system (Sasaki et al., 2021, Sasaki et al., 2025). Mature, dry seeds of *Oryza sativa* cv.

Sasanishiki, either with husks (paddy rice) or without husks (brown rice), were placed in Ziploc bags and exposed to the generated gases at a flow rate of 2.0 L min⁻¹. N₂O₅ treatments were applied for 10, 30, or 60 min, whereas O₃ treatment was applied for 60 min. Dry air supplied by the same apparatus was used as the control.

Following treatment, the seeds were imbibed in tap water and incubated at 18, 15, or 10°C. Seeds incubated at 18°C were maintained under a 16-h light/8-h dark photoperiod in an plant incubator (LH-200-RDS; NK System Ltd., Osaka, Japan), whereas those incubated at 15 or 10°C were maintained in darkness. Germination was defined as the emergence of the embryonic axis.

Germinated seeds were counted at 24-h intervals, and the germination percentage was calculated as the number of germinated seeds divided by the total number of seeds tested, multiplied by 100.

### Extraction of rice seed proteins and western blot analysis

Rice seeds were dehusked before tissue collection. Embryos and surrounding tissues were excised from five seeds per sample using a scalpel. The remaining portions of the same five seeds were then used to collect the bran fraction, enriched in the aleurone and subaleurone layers. These seed portions were processed in a bead-based cell disruptor (MS-100R; TOMY Ltd., Tokyo, Japan) with 1-mm zirconia beads (approximately 100 µL by volume; YTZ® ball; Nikkato Ltd., Sakai, Japan) and one 5-mm zirconia bead at 4,000 rpm for two cycles of 30 s at 4°C. The remaining starchy endosperm was subsequently removed, and the bran fraction was recovered.

The embryo and bran fractions were processed separately. Fresh 1-mm zirconia beads (approximately 100 µL by volume) and 250 µL of 1× SDS sample loading buffer were added to each fraction. Samples were homogenized at 5,000 rpm for three cycles of 30 s and then heated at 95°C for 15 min.

Protein extracts (approximately 10 µg per lane) were separated by SDS-PAGE using 10% precast gels (SuperSep Ace; FUJIFILM Wako Ltd., Osaka, Japan) and transferred onto polyvinylidene difluoride (PVDF) membranes with a pore size of 0.45 µm (Amersham™ Hybond® P Western blotting membranes, PVDF; Merck Ltd., Tokyo, Japan). Sample loading was normalized using several proteins whose abundance remained stable during imbibition as internal references.

Membranes were blocked with 5% nonfat milk for 1 h at room temperature and probed with the following primary antibodies: anti-3-nitrotyrosine (EPR27217-88, Abcam Ltd., Cambridge, UK; 1:2,500), anti-acetyl-lysine mouse monoclonal antibody (AAC01-S, Cytoskeleton Inc., Denver, USA; 1:2,000), and anti-ubiquitin (MK-11-3, MBL Ltd., Tokyo, Japan; 1:5,000). HRP-conjugated goat anti-rabbit IgG (H+L) (SA00001-2, Proteintech Inc., Rosemont, USA; 1:12,500) or HRP-conjugated AffiniPure goat anti-mouse IgG (H+L) (SA00001-1, Proteintech Inc., Rosemont, USA; 1:10,000) was used as the secondary antibody, as appropriate.

Immunoreactive bands were detected using Western Lightning Plus-ECL (PerkinElmer, Inc., Waltham, USA) according to the manufacturer’s instructions. Chemiluminescence images were acquired using a ChemiDoc imaging system (Bio-Rad Laboratories, Inc., Hercules, USA), and band intensities were quantified using Image Lab software (Bio-Rad Laboratories, Inc., Hercules, USA).

Coomassie brilliant blue (CBB) staining was also used to visualize total protein bands on membranes after western blotting and protein bands or spots following one- or two-dimensional electrophoresis. Selected protein bands or spots were subjected to MALDI-TOF MS (AB SCIEX TOF/TOF™ 5800, AB Sciex Japan, Tokyo, Japan) analysis for protein identification and characterization of post-translational modifications, including nitration and acetylation.

### LC-MS/MS analysis by mass spectrometry

Embryos (including surrounding tissues) and bran fractions isolated from rice seeds were homogenized, followed by protein precipitation using the methanol–chloroform method. Protein concentrations were determined using a Protein Assay BCA kit (Nacalai Tesque, Kyoto, Japan), and the samples were subsequently adjusted to a protein concentration of 1 mg/mL with PBS. Fifteen micrograms of protein were mixed with an equal volume of lysis buffer containing 4% SDS, 100 mM Tris-HCl (pH 8.0), and 20 mM NaCl. Subsequently, tris (2-carboxyethyl) phosphine (TCEP) was added to a final concentration of 25 mM, and the samples were incubated for 30 min at room temperature, followed by alkylation with 50 mM iodoacetamide for 30 min at room temperature in the dark. The mixture of Sera-MagTM SpeedBead Carboxylate-Modified [E3] and [E7] Magnetic Particles (Cytiva, Marlborough, MA, USA) was added to each samples. Three volumes of 100% ethanol were then added, and the samples were mixed at room temperature for 10 min. The beads were subsequently washed three times with 80% ethanol using a magnetic separation stand. After removal of the supernatant, Trypsin/Lys-C Mix (Promega, Madison, WI, USA) was added at an enzyme-to-protein ratio of 1:20, and the samples were incubated overnight at 37°C. Digestion was terminated by adding 5 µL of 20% trifluoroacetic acid (TFA) to 100 µL of the digest, resulting in a final TFA concentration of approximately 1%. The supernatant was collected using a magnetic separation stand and subsequently desalted using a GL-Tip SDB (GL Sciences Inc., Tokyo, Japan). The resulting solution was dried under vacuum and resuspended in 0.1% TFA in 2% acetonitrile. The resulting tryptic peptides were analyzed by nano-flow reverse-phase LC followed by tandem MS using a Q-Exactive hybrid mass spectrometer (Thermo Fisher Scientific, Inc., Waltham, USA). The capillary reverse-phase nanoLC–MS/MS system comprised a Dionex U3000 gradient pump equipped with a VICI CHEMINERT valve. The Q-Exactive mass spectrometer was equipped with a nano-electrospray ionization (NSI) source (AMR, Tokyo, Japan). The desalted peptides were loaded into a separation capillary C18 reverse-phase column (NTCC-360/100–3–125, 125 × 0.1 mm, Nikkyo Technos, Co., Ltd., Tokyo, Japan). Peptide spectra over a mass range of m/z 350–1,800 were recorded using an Xcalibur 3.0.63 system (Thermo Fisher Scientific, Inc., Waltham, USA). MS spectra were subsequently recorded followed by 10 data-dependent high-energy collisional dissociation (HCD) MS/MS spectra generated from the 10 highest intensity precursor ions.

### Data analysis

MS/MS spectra were interpreted, and peak lists were generated using Proteome Discoverer version 2.4.1.15 (Thermo Fisher Scientific, Inc., Waltham, USA) with the SEQUEST HT search engine. Trypsin was specified as the proteolytic enzyme, allowing up to two missed cleavages. The precursor mass tolerance was set to 10 ppm and the fragment mass tolerance to 0.02 Da. Carbamidomethylation of Cys, oxidation of Met, and NO (+28.990164 Da) and NO_2_ (+44.985078 Da) modification of Cys, Tyr, Trp, Phe, His, and Lys were specified as variable modifications. Peptide-spectrum matches (PSMs) were validated using Percolator with a target-decoy strategy, and identifications were filtered at a false discovery rate (FDR) of <1%. Modification site localization was evaluated using IMP-ptmRS.

For quantitative analysis, the intensity of each modified peptide was normalized to the abundance of its corresponding protein in the same sample. The resulting protein-abundance-normalized modified peptide intensities were compared between N₂O₅-treated samples and air-treated controls.

### In vitro modification of bovine serum albumin and ABI5 by plasma-generated RONS

Aliquots (1 mL) of purified bovine serum albumin (BSA) solution (20 µg mL⁻¹) were placed in 15-mL conical tubes and exposed to plasma-generated reactive oxygen and nitrogen species (RONS) by bubbling the gas through the solutions using a narrow nozzle. Following exposure, a 10-µL aliquot of each BSA solution was mixed with 10 µL of trypsin solution (10 ng/µL) prepared in 50 mM ammonium bicarbonate (ABC) and incubated overnight at 37°C. After digestion, 1–2 µL of each sample was spotted onto a MALDI target plate, mixed with α-cyano-4-hydroxycinnamic acid (CHCA) matrix solution, and allowed to dry. Matrix-assisted laser desorption/ionization time-of-flight mass spectrometry (MALDI-TOF MS) and tandem mass spectrometry (MS/MS) were performed using an Applied Biosystems 5800 TOF/TOF System (AB Sciex Japan, Tokyo, Japan). Peptide mass fingerprinting searches were performed using MS-Fit within ProteinProspector (University of California, San Francisco; https://prospector.ucsf.edu/prospector/html/instruct/fitman.htm). MS/MS data were analyzed using ProteinPilot software (AB Sciex Japan, Tokyo, Japan) to identify peptide sequences and amino acid modifications. BSA residue numbering is based on the precursor sequence in UniProt entry P02769.

Aliquots (50 µL) of recombinant *Oryza sativa* ABI5 protein with a His tag (ABIN7580912, antibodies-online GmbH., Aachen, Germany) solution (20 µg mL⁻¹) were placed in 1.5-mL Eppendorf tubes and exposed to plasma-generated N₂O₅ gas for 5, 10, and 15 sec. 50 µL of 2× SDS sample loading buffer were added to each tube and heated at 95°C for 15 min. The ABI5 protein was analyzed using 10% SDS PAGE with CBB staining.

### Statistical analysis

Differences in germination percentages between gas-treated seeds and the corresponding dry-air controls were evaluated using a chi-square (χ²) test at each incubation temperature and observation time point. All other quantitative comparisons between two groups were performed using Student’s T-test in Microsoft Excel. Differences were considered statistically significant at p < 0.05.

## Results

### Promotion of rice seed germination and seedling growth by N₂O₅ gas exposure

To assess the effects of N₂O₅ gas exposure on rice seed germination, dry seeds with husks were exposed to N₂O₅ gas for 10, 30, or 60 min, washed once, and then imbibed in tap water. Germination was monitored at 10, 15, and 18°C (Fig. 1). Lower incubation temperatures were associated with delayed germination in all treatment groups. At 18°C, germination was largely complete within approximately 6–7 days, whereas approximately 8–10 days were required at 15°C. At 10°C, germination proceeded more slowly and continued throughout the 20-day observation period.

**Figure 1.**
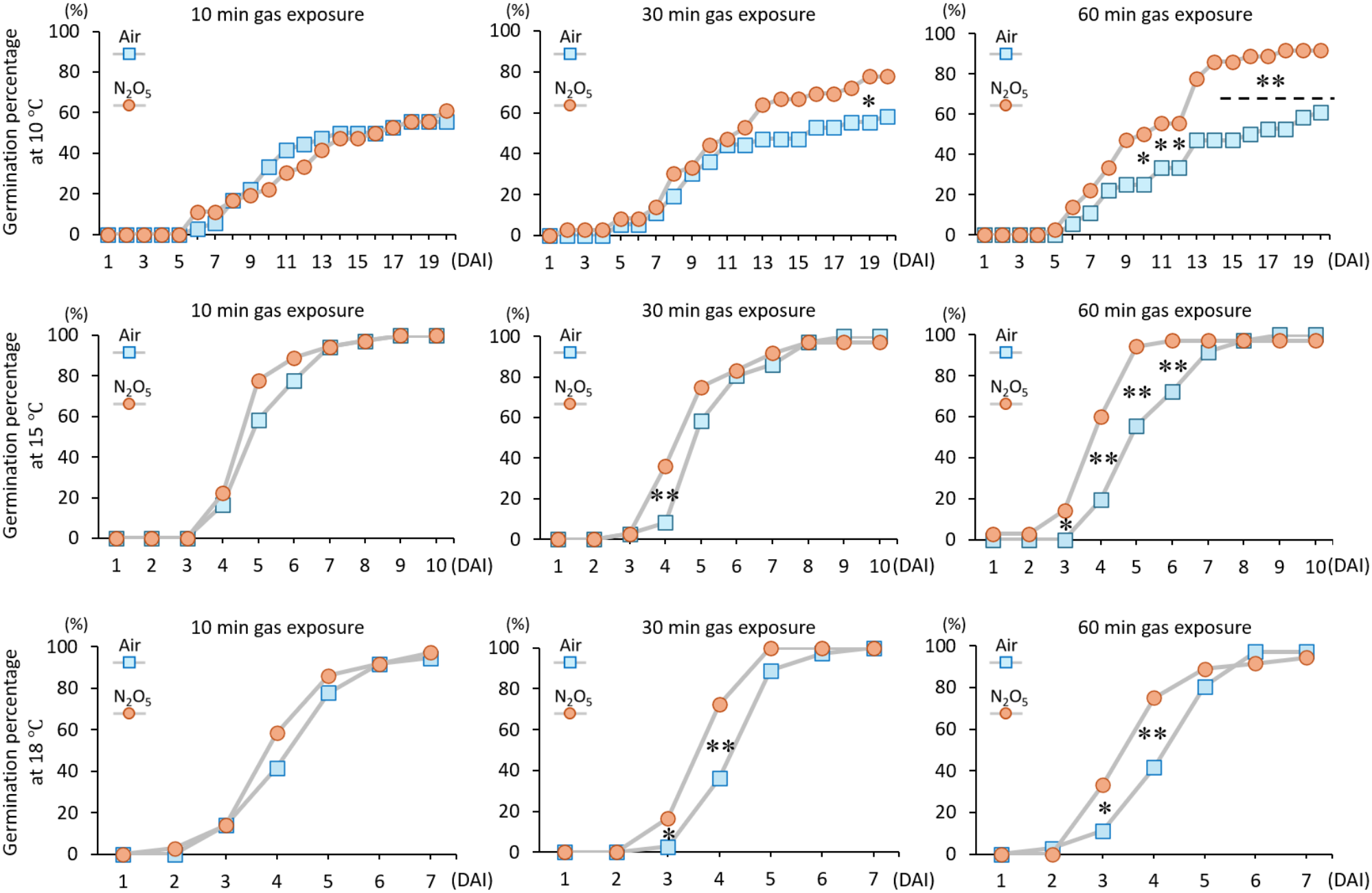
Promotion of rice seed germination by N₂O₅ gas exposure. Mature rice seeds with husks were placed in Ziploc bags and exposed to either N₂O₅ gas (delivery rate, 0.32 µmol s⁻¹; gas flow rate, 2.0 L min⁻¹) or dry air for 10, 30, or 60 min. Following treatment, individual seeds were transferred to separate wells of a 24-well plate, each containing 1 mL of tap water. Seeds were incubated at 18, 15, or 10°C, and germination percentages were recorded daily. Orange circles indicate N₂O₅-treated seeds, and blue squares indicate dry-air controls. More than 24 seeds were examined per treatment (n > 24). Statistical significance was assessed using a chi-square (χ²) test. Asterisks indicate significant differences between N₂O₅-treated seeds and the corresponding dry-air controls (*p* < 0.05; p < 0.01, indicated by one and two asterisks, respectively). DAI, days after imbibition.

N₂O₅ exposure promoted germination, with the magnitude of the response varying with exposure duration and incubation conditions. The effect was evident after 30 min of exposure and became more pronounced after 60 min. At 18°C, the 30- and 60-min treatments significantly increased germination percentages relative to the dry-air controls on days 3 and 4 after imbibition, whereas the 10-min treatment produced no statistically significant increase (Fig. 1A). The germination-promoting effect was more pronounced at lower temperatures, with greater differences between treated seeds and controls in germination progression and the germination percentage reached by the end of the observation period (Fig. 1).

At 18°C, the estimated time required for 50% of seeds to germinate decreased from approximately 4.5 days in the dry-air controls to approximately 3.5 days following 60 min of N₂O₅ exposure. The corresponding advance in germination was approximately 1.5 days at 15°C and approximately one week at 10°C.

Because O₃ was present as a minor component of the plasma-generated N₂O₅ gas, its effects on germination were examined separately. Exposure to O₃ gas for 60 min did not significantly promote germination at either 15 or 18°C (Fig. S1). Thus, O₃ exposure alone did not reproduce the germination-promoting effect of the N₂O₅-containing gas under the conditions tested. A similar effect—the promotion of rice seed germination by plasma-generated N₂O₅—was also observed when using a different cultivar, “Nipponbare” (data not shown).

N₂O₅ treatment also promoted seedling development under submerged conditions at 23°C. Treated seedlings showed enhanced root development at 6 and 9 days after imbibition (Fig. 2), together with shorter coleoptiles and earlier emergence of the first leaf than the controls. Measurements of shoot and main root lengths at 30 days after imbibition provided further evidence of enhanced seedling growth following N₂O₅ exposure (Fig. S2).

**Figure 2.**
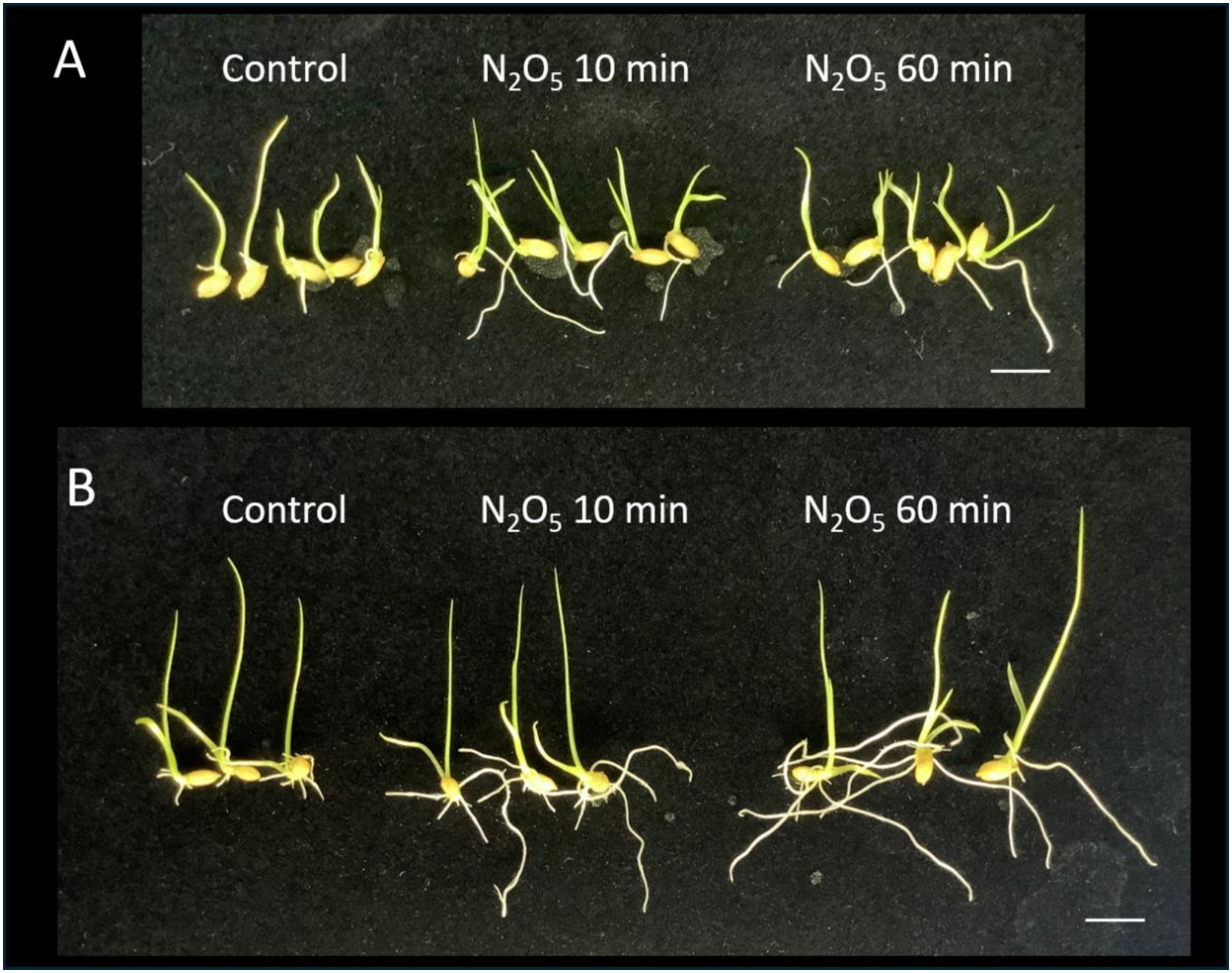
Promotion of rice seedling growth by N₂O₅ gas exposure. Representative images of rice seedlings grown under submerged conditions at 23°C following exposure of dry seeds to N₂O₅ gas for 10 or 60 min or to dry air for 60 min. Seedlings were photographed at 6 (A) and 9 (B) days after imbibition. Scale bars, 1 cm.

### Nitration, nitrosation, and S-nitrosylation of rice seed proteins following N₂O₅ gas exposure

To determine whether N₂O₅ exposure induces protein tyrosine nitration before imbibition, protein extracts from embryos and surrounding tissues of N₂O₅-treated and air-treated dry seeds were analyzed by western blotting using an anti-3-nitrotyrosine antibody (Fig. 3).

**Figure 3.**
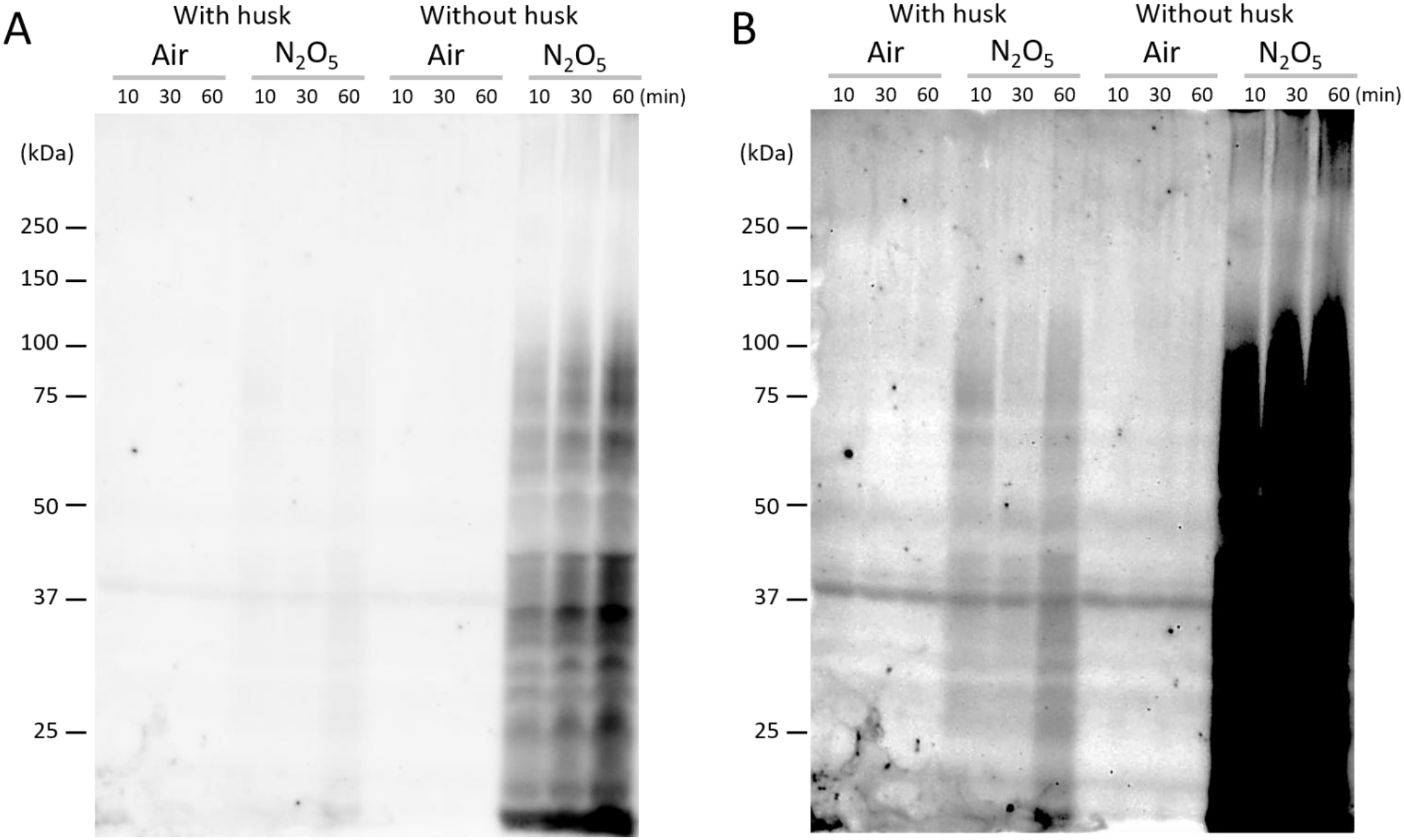
Western blot analysis of protein tyrosine nitration in rice seed embryos and surrounding tissues following N₂O₅ exposure. Dry rice seeds with or without husks were exposed to either dry air or N₂O₅ gas for 10, 30, or 60 min. (A) Proteins extracted from excised embryos and surrounding tissues were analyzed by western blotting using an anti-3-nitrotyrosine antibody. (B) A longer chemiluminescence exposure of the blot shown in (A), used to visualize weak signals.

In seeds without husks, N₂O₅ exposure increased tyrosine nitration signals from multiple proteins in an exposure-duration-dependent manner. Longer chemiluminescence image exposures revealed a similar pattern of nitrated protein bands in seeds with husks. Signal quantification indicated that nitration signals in seeds with husks were approximately one-twentieth of those in seeds without husks. Nevertheless, increased nitration was detected in seeds with husks following exposure under conditions that promoted germination. Weak nitration signals were also detected in air-treated controls.

To identify modified proteins and residues, we performed proteomic analysis of embryo and bran fractions from seeds without husks following 60 min of N₂O₅ exposure. Table 1 summarizes peptides for which modification-associated signals increased significantly following treatment. The identified proteins included the seed storage protein 63-kDa globulin-like protein GLB63 (Q75GX9), the class III peroxidase POX-2/OsPrx109 (Q7F1U2), coleoptile phototropism protein 1 (CPT1/NPH3; Q5KS50), and several metabolic enzymes.

**Table 1.** Nitro/nitroso-proteins of rice seeds following N_2_O_5_ gas exposure.

| **UniProt #** | **Master Protein Descriptions** | **Sequence †** | **Modifications** | **Abundance‡: cont** | **Abundance‡: N<sub>2</sub>O<sub>5</sub> exp** | **§** |
|---|---|---|---|---|---|---|
| Q8LQ70 | 6-phosphogluconate dehydrogenase | AAAAAADVIFLMVGFPSDVR | M12(Oxidation); F15(Nitro) | nd | 5240254.5 | e |
| Q2QZ84 | Glycosyl hydrolase family 3 | IGLPAYR | Y6(Nitro) | 2764436.5 | 4829777.5 | e |
| Q10ES5 | Os03g0762900 protein | YLSDAWITTLGMR | Y1(Nitrosyl); M12(Oxidation) | nd | 2482541.5 | e |
| Q9SXP2 | Formate dehydrogenase 1, mitochondrial | GAIMDTQAVADACSSGQVAGYGGDVWFPQPAPK | C13(Nitrosyl); Y21(Nitrosyl) | nd | 626557.3 | b |
| P0C5D1 | 1-Cys peroxiredoxin B | LLGFSCDDVESHK | F4(Nitro) | nd | 690572.1 | e |
| Q7F1U2 | Peroxidase | AQVEAACKQTVSCADILAVAAR | C13(Nitrosyl) | 347128.8 | 803064.3 | b |
| Q8H3A6 | non-specific serine/threonine protein kinase | EQSLVEYARPCLR | Y7(Nitro) | 88283.2 | 318924.8 | b |
| Q75GX9 | 63 kDa globulin-like protein | QGDVFVAPAGTINYLANTDGR | F5(Nitro); Y14(Nitrosyl) | nd | 500959.5 | e |
| Q7G466 | phosphoenolpyruvate carboxykinase (ATP) | GSFITSSGALATLSGAKTGR | F3(Nitro) | nd | 173597.4 | b |
| Q0DZ67 | Os02g0642700 protein | IAPAFQTR | F5(Nitro) | 6306.3 | 247902.8 | e |
| Q67WM8 | Os06g0644900 protein | FYLERIDGQPRPPPGELDAGR | F1(Nitro); Y2(Nitro) | 212916.7 | 325646.0 | b |
| Q5KS50 | Coleoptile phototropism protein 1 | FDLIGAAITHYASK | Y11(Nitrosyl) | nd | 619240.6 | e |
| Q84YR7 | Os07g0456700 protein | WGCLSSLCRPR | W1(Nitro); C3(Nitrosyl) | nd | 99551.5 | e |
| B7F007 | Os11g0537900 protein | QGGDDDGGGSSGLPASGVWIR | W19(Nitro) | nd | 76580.0 | e |
| A0A0P0WXV9 | Os06g0568400 protein | DEAAVVGEVGYVR | Y11(Nitro) | 33143.8 | 69687.4 | b |
| Q5SND3 | Os06g0172000 protein | AHELFQAMVDEGCAPNLESYTALVSAYSR | C13(Carbamidomethyl); Y27(Nitro) | nd | 118529.2 | e |

† Peptide-spectrum matches were filtered as a false discovery rate (FDR) of <1%.
‡ The intensity of each modified peptide was normalized to the abundance of its corresponding protein in the same sample. The resulting protein-abundance-normalized modified peptide intensities were compared between N_2_O_5_-treated samples and air-treated controls.
§ e: Proteins extracted from embryos and surrounding tissues; b: Proteins extracted from bran.

In GLB63, nitration of Phe195 and nitrosation of Tyr204 increased significantly following N₂O₅ exposure (Table 1). Mapping these residues onto the predicted structure obtained from the AlphaFold Protein Structure Database placed both residues at interfaces between adjacent β-sheets (Fig. 4A).

**Figure 4.**
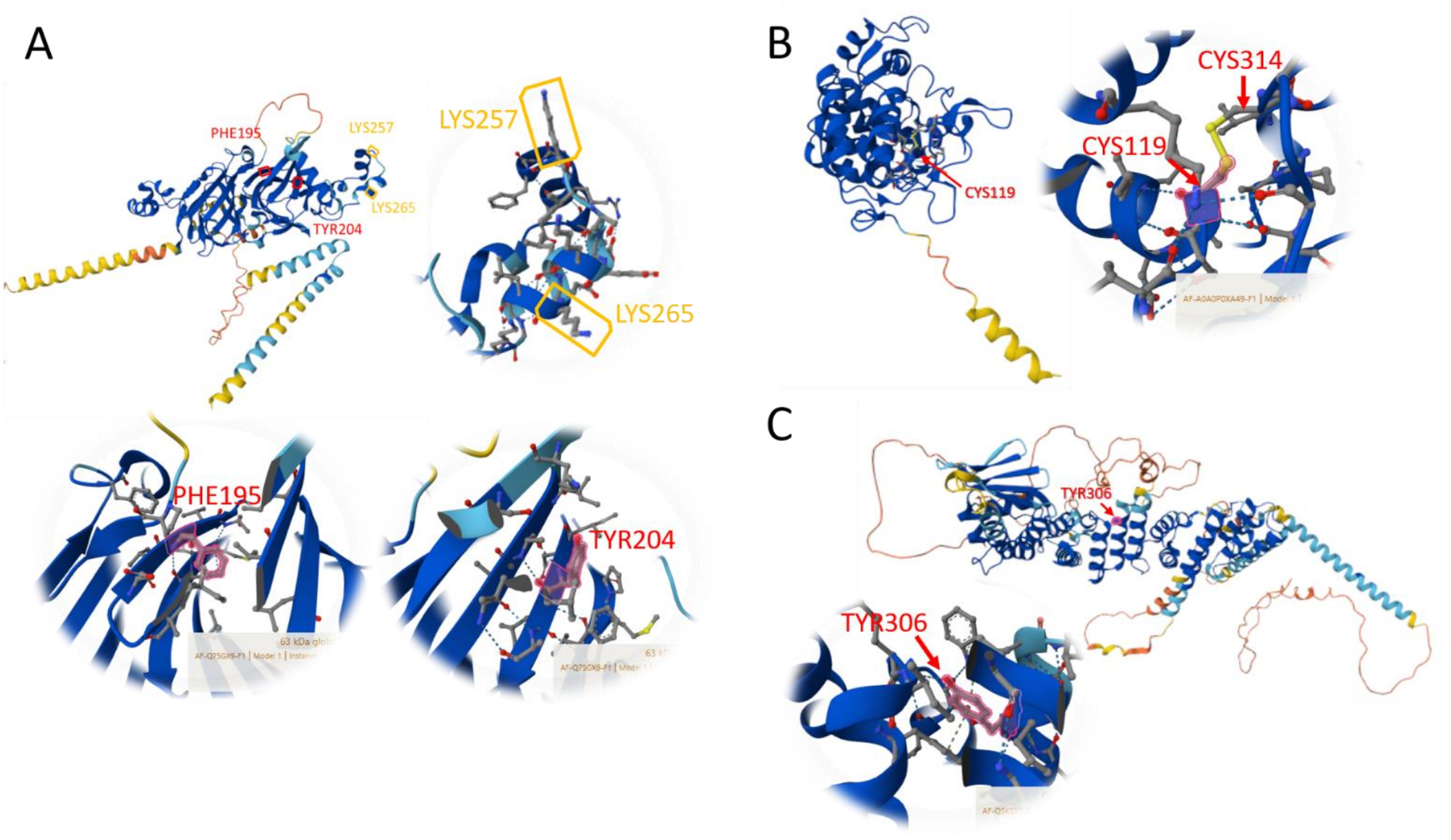
Predicted structures showing nitration, nitrosation, and S-nitrosylation sites in rice seed proteins. AlphaFold-predicted structures of GLB63, POX-2/OsPrx109, and CPT1/NPH3 are shown with the indicated modified residues. (A) The seed storage protein GLB63. Nitration of Phe195 and nitrosation of Tyr204 increased significantly following N₂O₅ exposure. Lys257 and Lys265, previously reported as acetylation sites (Meng et al., 2018), are also shown in the enlarged view. (B) The class III peroxidase POX-2/OsPrx109. *S*-nitrosylation of Cys119 increased significantly following N₂O₅ exposure. Cys119 and Cys314 are positioned in proximity in the predicted structure, consistent with a potential disulfide linkage in the unmodified protein. (C) Coleoptile phototropism protein 1 (CPT1/NPH3). Nitrosation of Tyr306 increased significantly following N₂O₅ exposure. Reported increases refer to modified peptide intensities normalized to the abundance of the corresponding protein (Table 1).

In POX-2/OsPrx109, *S*-nitrosylation of Cys119 increased significantly following exposure (Table 1). Inspection of the predicted structure placed Cys119 in proximity to Cys314, consistent with a potential disulfide linkage in the unmodified protein (Fig. 4B). Both residues were conserved among the class III peroxidases examined.

In CPT1/NPH3, nitrosation of Tyr306 increased significantly following exposure (Table 1). This residue was located at an interface between neighboring α-helices in the predicted structure (Fig. 4C).

### Changes in storage-protein acetylation signals and abundance during imbibition following N₂O₅ exposure

We next examined storage-protein acetylation signals and abundance during imbibition of rice seeds with intact husks following 60 min of N₂O₅ exposure, a treatment that significantly promoted germination (Fig. 1).

MALDI-TOF MS followed by MS-Fit analysis identified both GLB63 and Cupincin in a major SDS-PAGE band with an apparent molecular mass of approximately 50 kDa, indicating that the proteins co-migrated under the conditions used (Fig. S3). Immunoblotting with an anti-acetyl-lysine antibody revealed a strong signal at the position of this band in dry seeds from both treatment groups (arrow in Fig. 5A). The signal intensity decreased at 3 days after imbibition (DAI) in air-treated controls, whereas a decrease was observed one day earlier, at 2 DAI, in N₂O₅-treated seeds.

**Figure 5.**
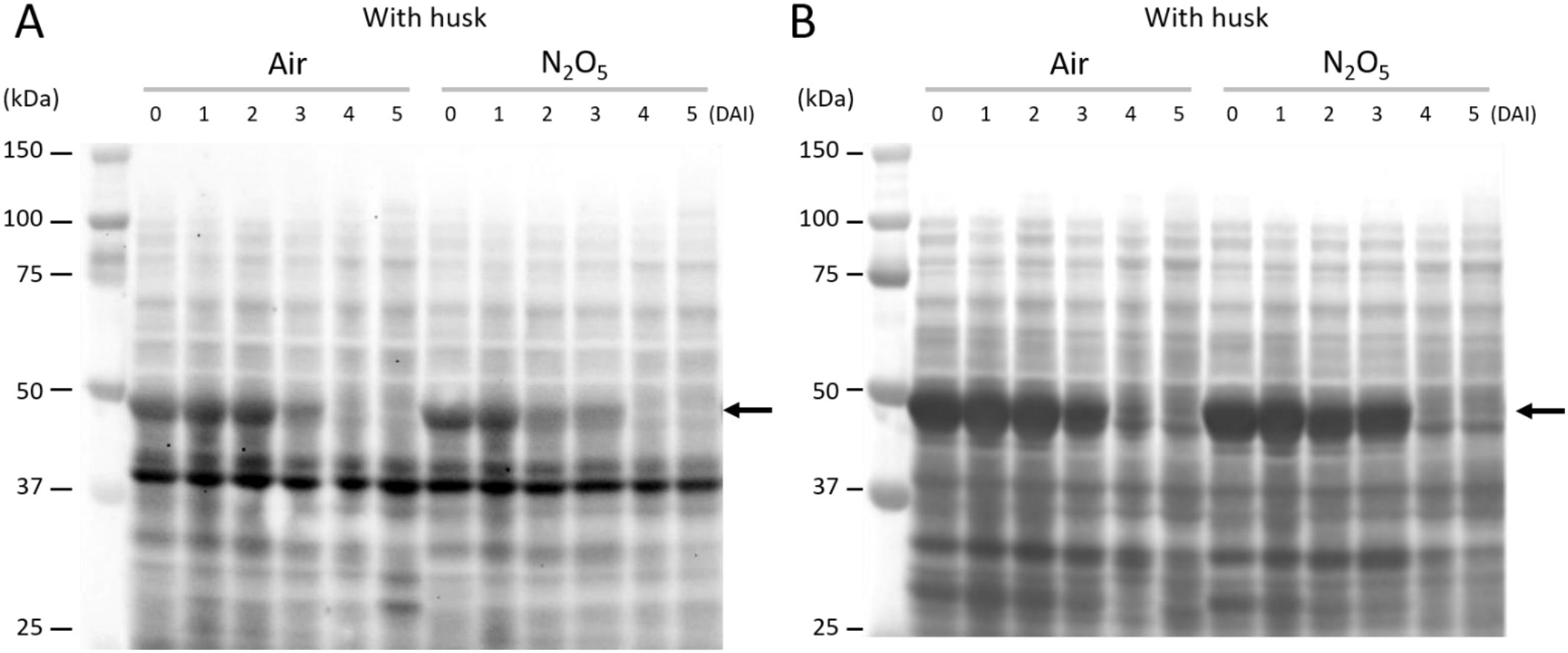
Changes in acetylation signals and abundance of the GLB63/Cupincin-containing protein band during imbibition following N₂O₅ exposure. Rice seeds with husks were exposed to either N₂O₅ gas or dry air for 60 min and then imbibed in water. (A) Proteins extracted from excised embryos and surrounding tissues at the indicated time points were analyzed by western blotting using an anti-acetyl-lysine antibody. The arrow indicates the approximately 50-kDa band containing GLB63 and Cupincin, identified by MALDI-TOF MS peptide mass fingerprinting using MS-Fit (Fig. S3). (B) The same membrane was subsequently stained with Coomassie Brilliant Blue (CBB) to visualize the corresponding protein band. DAI, days after imbibition.

The same membrane was subsequently stained with Coomassie Brilliant Blue (CBB) to visualize the corresponding protein band. In both groups, the approximately 50-kDa band containing GLB63 and Cupincin remained readily detectable through 3 DAI. In treated seeds, however, the band had almost completely disappeared by 4 DAI, whereas its disappearance was delayed in the controls (Fig. 5B).

Thus, N₂O₅ treatment advanced the decline in the acetyl-lysine signal associated with the GLB63/Cupincin-containing band by approximately one day and accelerated the subsequent loss of the corresponding protein band during imbibition.

### Effects of N₂O₅ exposure on protein ubiquitination during imbibition

To examine whether N₂O₅ exposure affects protein ubiquitination during imbibition, rice seeds with husks were exposed to either N₂O₅ gas or dry air for 60 min and then imbibed in water at 18 or 10°C. Proteins extracted from excised embryos and surrounding tissues at the indicated time points were analyzed by western blotting using an anti-ubiquitin antibody.

At both temperatures, ubiquitin-reactive signals increased markedly at 24 h after imbibition relative to those in dry seeds (Fig. 6). The increase was slightly more pronounced in N₂O₅-treated seeds than in air-treated controls. These results suggest that N₂O₅ exposure may enhance the accumulation of ubiquitinated proteins during early imbibition.

**Figure 6.**
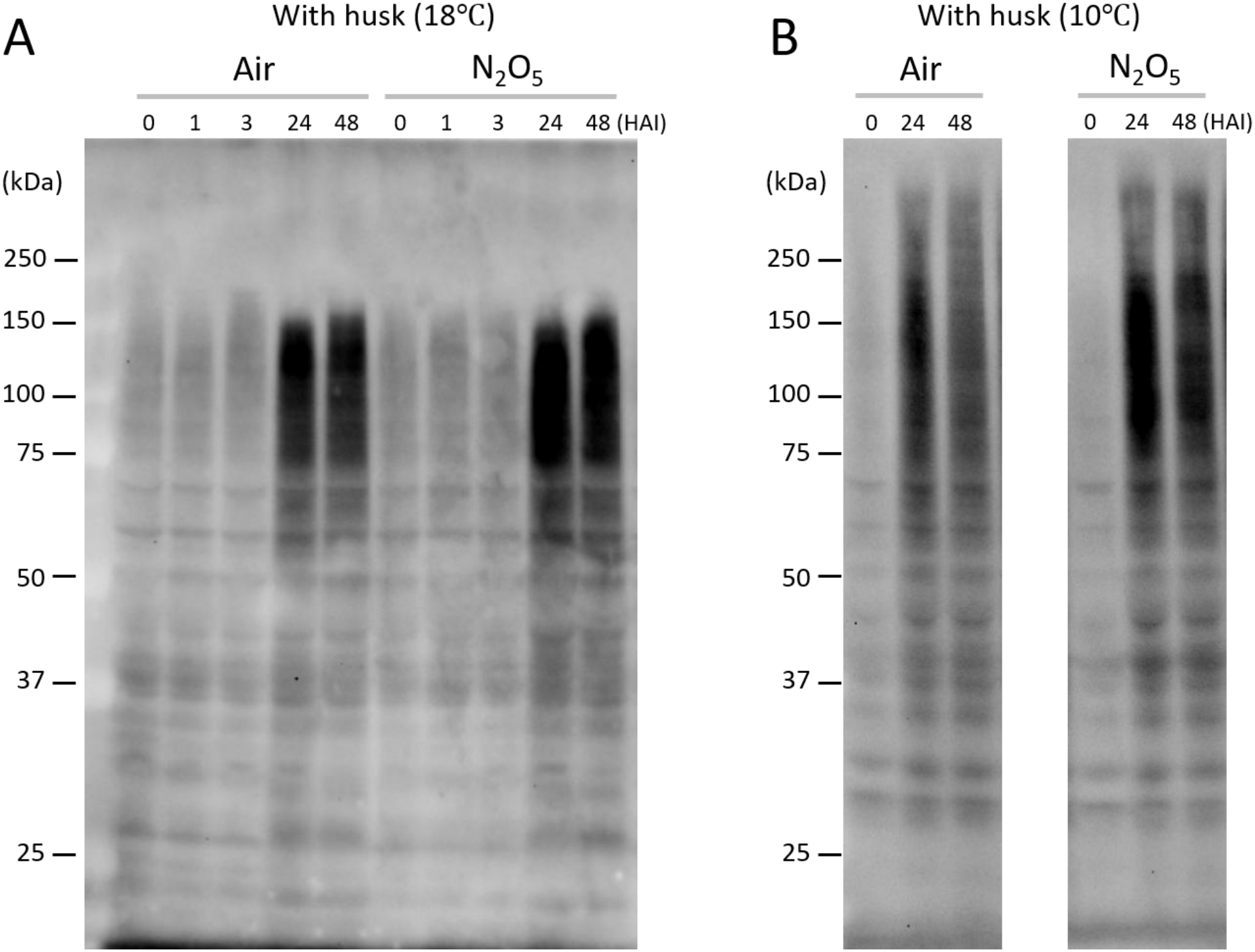
Changes in protein ubiquitination during imbibition following N₂O₅ exposure. Rice seeds with husks were exposed to either N₂O₅ gas or dry air for 60 min and then imbibed in water at 18°C (A) or 10°C (B). Proteins extracted from excised embryos and surrounding tissues at the indicated time points were analyzed by western blotting using an anti-ubiquitin antibody. HAI, hours after imbibition.

### In vitro effects of plasma-generated reactive gases on protein modification and electrophoretic behavior

Protein modifications were detected in dry rice seeds following N₂O₅ exposure before imbibition (Fig. 3; Table 1). To characterize the protein-modifying capacity of the treatment system in the absence of cellular processes, we first examined BSA as a model protein. The effects of plasma-generated N₂O₅ gas were compared with those of NOₓ gas, O₃ gas, and 50 mM HNO₃. Following treatment, BSA samples were digested with trypsin and analyzed by MALDI-TOF MS peptide mass fingerprinting.

The untreated control and the sample treated with 50 mM HNO₃ showed similar major peptide peak patterns and intensities. In both samples, a peak at *m/z* 721.3 was detected, corresponding to a mass increase of approximately 32 Da relative to the unmodified peptide spanning residues 236–241 (*m/z* 689.3). This peak was assigned to dioxidation (Fig. 7; Table S1).

**Figure 7.**
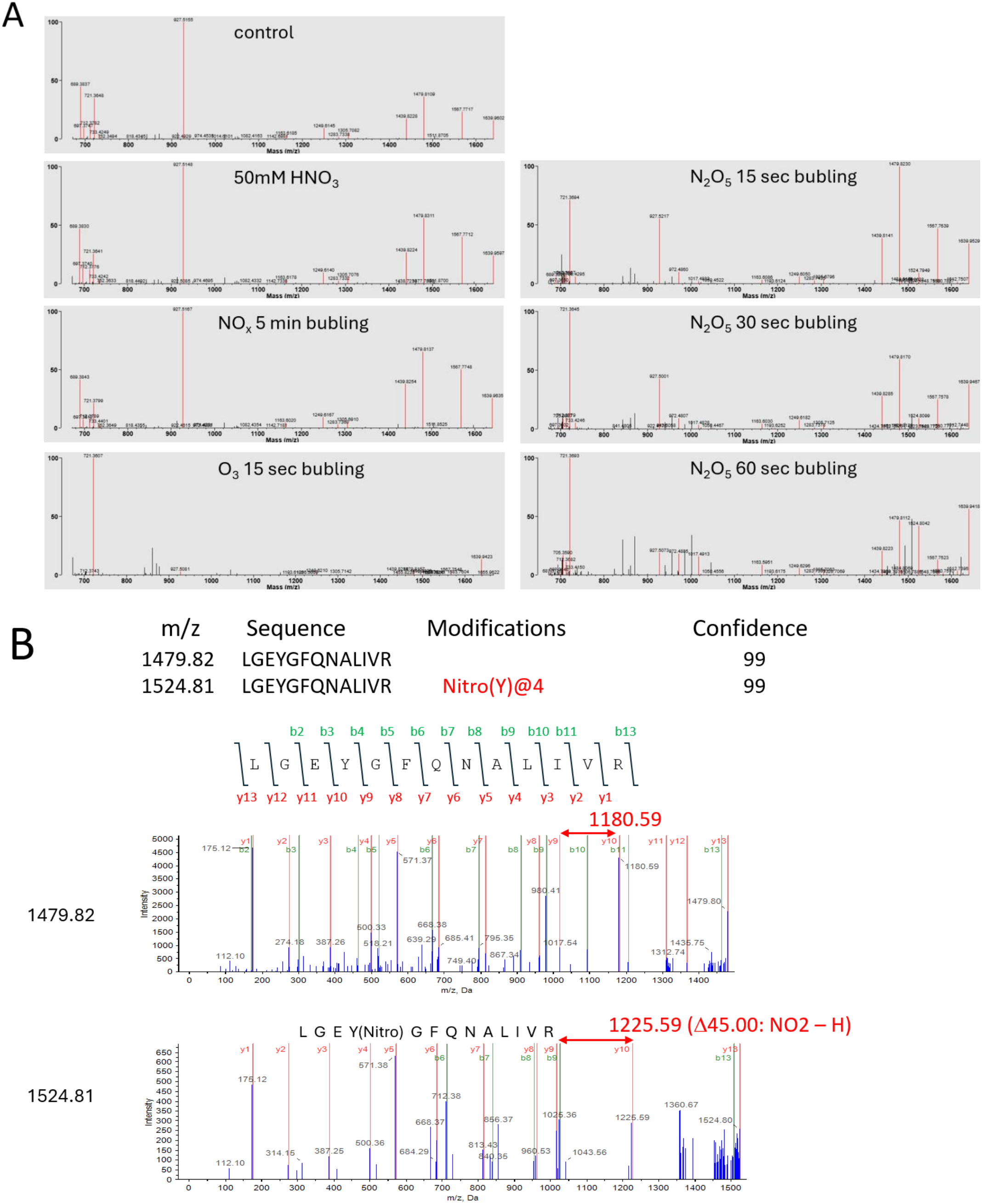
MALDI-TOF MS spectra of BSA-derived tryptic peptides following exposure to plasma-generated reactive gases or HNO₃. (A) BSA solutions were subjected to the indicated treatments with N₂O₅, NOₓ, O₃, or HNO₃ and subsequently digested with trypsin. The resulting peptides were analyzed by MALDI-TOF MS, and peptide mass fingerprinting searches were performed using MS-Fit within ProteinProspector. BSA, bovine serum albumin. (B) MS/MS spectra of unmodified and nitrated BSA peptides with precursor ions at m/z 1479.8 and 1524.8. MS/MS data were analyzed using ProteinPilot version 4.0. The peptide sequence identified at a confidence level of 99% is shown above each spectrum. The precursor ions at *m/z* 1479.8 and 1524.8 correspond to the unmodified and mononitrated forms, respectively, of LGEYGFQNALIVR, spanning residues 421–433 of the BSA precursor sequence (UniProt: P02769). Nitration was assigned to Tyr424, the fourth residue of the peptide, and is denoted as Y(Nitro). Annotated b- and y-ion peaks support the peptide sequence and nitration-site assignment.

Bubbling NOₓ gas through the BSA solution for 5 min reduced the intensity of the intact BSA band on SDS-PAGE (Fig. S4). Peptide mass fingerprinting detected additional weak peaks at *m/z* 972.4 and 1524.7, which were assigned to nitrated peptides (Fig. 7; Table S1). O₃ exposure caused a marked loss of the intact BSA band within 15 s (Fig. S4). In the peptide mass spectrum obtained after 15 s of O₃ exposure, the dioxidized peptide peak at *m/z* 721.3 was the most prominent, and additional oxidative modifications were identified at five other sites (Fig. 7; Table S1).

N₂O₅ exposure also caused a marked loss of the intact BSA band within 60 s (Fig. S4). Peptide mass fingerprinting of samples exposed to N₂O₅ for 15, 30, or 60 s revealed more pronounced nitration- and nitrosylation-associated signals than those observed under the other treatment conditions (Fig. 7A; Table S1). In particular, signals corresponding to approximately +45-Da mass increments increased with exposure duration. The peptide spanning residues 161–167 (m/z 927.5) produced peaks at *m/z* 972.4 and 1017.4, assigned to mononitration and dinitration, respectively. The peptide LGEYGFQNALIVR, spanning residues 421–433 of the BSA precursor sequence (UniProt: P02769), produced an additional peak at *m/z* 1524.8, corresponding to an approximately 45-Da increase relative to the unmodified peptide at *m/z* 1479.8.

MS/MS analysis of the unmodified and modified peptides at *m/z* 1479.8 and 1524.8 supported identification of the sequence LGEYGFQNALIVR and localized the nitration site to Tyr424, the fourth residue of the peptide (Fig. 7B). Together, the mass fingerprinting and MS/MS results support the ability of the N₂O₅ treatment system to induce protein nitration and nitrosylation in a cell-free system.

To extend the in vitro analysis to a germination-related protein, we examined purified recombinant rice ABI5. Solutions of His-tagged recombinant ABI5 were exposed to N₂O₅ gas for 5, 10, or 15 s and analyzed by SDS-PAGE followed by CBB staining (Fig. 8). N₂O₅ exposure induced a slight upward shift in the ABI5 band, accompanied by a reduction in the intensity of the full-length ABI5 band.

**Figure 8.**
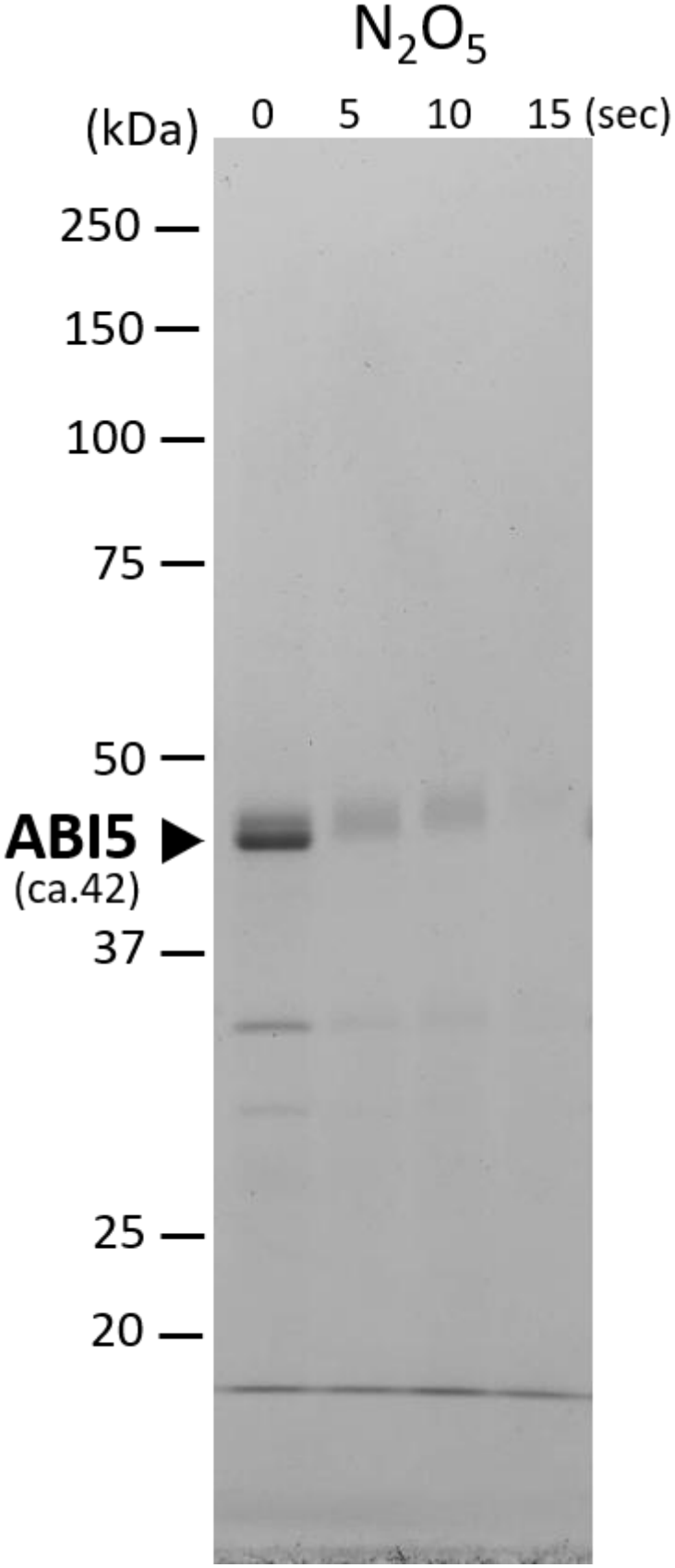
Changes in recombinant rice ABI5 electrophoretic mobility following N₂O₅ exposure in vitro. Purified His-tagged recombinant rice ABI5 solutions were exposed to N₂O₅ gas for the indicated durations. Equal volumes of the samples were separated by SDS-PAGE, and proteins were visualized by CBB staining. N₂O₅ exposure induced a slight upward shift in the ABI5 band, accompanied by a reduction in the intensity of the full-length band.

## Discussion

This study demonstrates that exposure to plasma-generated dinitrogen pentoxide (N₂O₅) gas enhances rice seed germination, particularly under low-temperature conditions, and promotes early root growth, with the germination response depending on exposure duration. The accompanying protein modifications suggest that N₂O₅ exposure chemically primes dry seeds for subsequent germination-associated processes. This interpretation is consistent with the established roles of reactive nitrogen species (RNS) in regulating protein activity, stability, and signaling through post-translational modifications (PTMs) (Begara-Morales et al., 2016; Mata-Pérez et al., 2023).

The detection of nitration at tyrosine, phenylalanine, and tryptophan residues, protein *S*-nitrosylation, and additional nitrosation at tyrosine residues in dry seeds indicates that treatment-induced modifications were established before imbibition. These modifications may influence protein function and turnover after water uptake. Tyrosine nitration and *S*-nitrosylation are not exclusively markers of nitro-oxidative stress; they can also regulate enzyme activity and signal transduction, depending on the target protein, modified residue, and physiological context (Radi, 2013; Begara-Morales et al., 2016; Mata-Pérez et al., 2023). Thus, modifications established during gas treatment may provide a molecular link to subsequent physiological responses.

Modified residues were identified in the seed storage protein GLB63, class III peroxidases, and the phototropism-related protein CPT1/NPH3, highlighting potential targets associated with reserve mobilization, redox regulation, and early seedling development. Structural mapping suggests that these modifications could alter local interactions, protein stability, or accessibility to proteases, although it does not establish conformational changes or enhanced degradation. The earlier loss of the GLB63/Cupincin-containing band in treated seeds is consistent with accelerated storage-protein mobilization during imbibition and the broader importance of proteostasis during germination (Oracz & Stawska 2016).

Changes in acetylation may also be associated with storage-protein turnover. Extensive lysine acetylation has been reported in major storage proteins of developing rice seeds (Meng et al., 2018). Lysine acetylation neutralizes the positive charge of lysine side chains and can modulate protein interactions and stability in a target- and site-dependent manner (Choudhary et al., 2014; Drazic et al., 2016). In the present study, the acetyl-lysine signal associated with the GLB63/Cupincin-containing band declined before the corresponding CBB-stained band disappeared, and this decline occurred approximately one day earlier in N₂O₅-treated seeds than in controls. This pattern is consistent with a reduction in acetylation preceding storage-protein degradation. However, co-migration prevents assignment of these changes to either protein individually, and the acetyl-lysine signal alone cannot distinguish deacetylation from a reduction in the abundance of acetylated proteins. Whether altered acetylation contributes to storage-protein turnover, independently or together with nitration or nitrosation, remains unresolved.

The in vitro experiments using bovine serum albumin (BSA) further demonstrate the protein-modifying capacity of the N₂O₅ treatment system. Under the conditions tested, this treatment induced greater nitration and *S*-nitrosylation than the NOₓ, O₃, or HNO₃ treatments. These results support a distinctive biochemical effect of the N₂O₅ exposure system but do not establish N₂O₅ as the sole reactive species responsible. Differences in delivered dose and reaction conditions, together with other reactive species in plasma-generated gas, should therefore be considered when interpreting these comparisons (Sasaki et al., 2025).

N₂O₅ exposure also induced a slight upward electrophoretic band shift in purified recombinant rice ABSCISIC ACID INSENSITIVE 5 (ABI5), demonstrating that the treatment can alter the electrophoretic behavior of this germination regulator in vitro. However, this observation does not identify the underlying modification or establish an effect on ABI5 activity or stability in seeds. In *Arabidopsis thaliana*, *S*-nitrosylation of ABI5 at Cys153 promotes its degradation through CULLIN4-based and KEEP ON GOING E3 ubiquitin ligases, facilitating germination and seedling growth (Albertos et al., 2015). This established mechanism provides a rationale for investigating whether N₂O₅-associated modifications influence rice ABI5 function. Such studies will require identification of the modifications induced in vitro and verification of their occurrence and functional consequences in seeds.

Indirect RNS-dependent pathways may also contribute to post-imbibition responses. Mata-Pérez et al. (2025) showed that nitro-linolenic acid modulates *S*-nitrosothiol (SNO) metabolism through NO-dependent *S*-nitrosylation and inhibition of *S*-nitrosoglutathione reductase 1 (GSNOR1). They also demonstrated ABI5 *S*-nitrosylation in vitro and linked increased nitro-fatty acid (NO₂-FA) abundance to reduced ABI5 accumulation and enhanced germination. If N₂O₅ exposure promotes NO₂-FA formation in rice seeds, changes in NO release and *S*-nitrosoglutathione (GSNO)/SNO homeostasis could influence germination-associated signaling after imbibition. RNS-dependent regulation of ABA biosynthesis is another possibility: the molybdenum cofactor sulfurase ABA3, which is required for activation of aldehyde oxidase involved in the final step of ABA biosynthesis, was identified as a potential target of tyrosine nitration in Arabidopsis (Lozano-Juste et al., 2011).

However, neither NO₂-FA formation nor nitration-dependent inhibition of ABA3 has been demonstrated in the present system, and these pathways remain hypotheses for future investigation. Collectively, the findings support a working model in which N₂O₅ exposure establishes protein modifications in dry seeds, followed by changes in acetylation signals, protein ubiquitination, and storage-protein abundance during imbibition. These responses may contribute to enhanced germination, consistent with the broader involvement of redox-dependent processes in dormancy release and germination (Bailly, 2004; Oracz et al., 2007). Nevertheless, the causal relationships among these molecular events remain unresolved. In particular, the observed increase in protein ubiquitination cannot yet be assigned specifically to GLB63 or Cupincin. Although N₂O₅-derived nitrate can serve as a nitrogen source in other plant systems (Takeshi et al., 2024; Yamanashi et al., 2024; Kaneko et al., 2026), its contribution to the responses observed here also remains to be determined.

Future studies should establish whether the identified modifications contribute to protein turnover and germination or accompany the faster progression of germination in treated seeds. Time-resolved analyses, including comparisons at equivalent germination stages, and functional characterization of candidate modification sites would help resolve these alternatives. Analysis of ABA and gibberellin signaling, NO₂-FAs, and GSNO/SNO metabolism could further distinguish modifications established during gas treatment from subsequent signaling responses. Calcium signaling and secondary metabolism are additional candidates, given the reported Ca²⁺ responses in Arabidopsis and changes in secondary-metabolite profiles in sweet basil following N₂O₅ exposure (Sasaki et al., 2025; Tateishi et al., 2024).

For practical application, treatment conditions should be optimized across seed lots and physiological states to define a reproducible range that improves germination and early growth without compromising seed viability. The promotion of germination at low temperatures and root development under submerged conditions supports further evaluation of N₂O₅-based seed treatment for early-spring direct seeding of rice, including aerial sowing. Its suitability for such applications will require validation of treatment scalability, persistence of the treatment effect during storage, and seedling establishment under field-relevant conditions.

## Conclusion

Plasma-generated N₂O₅ gas promoted rice seed germination, particularly at low temperatures, and enhanced early root development under submerged conditions. Ozone exposure did not produce a comparable germination response, indicating that the effect is not a general consequence of oxidative gas treatment. In dry seeds, N₂O₅ exposure increased protein tyrosine nitration and introduced nitration, nitrosation, and *S*-nitrosylation at specific sites in storage proteins and other proteins. After imbibition, treated seeds showed an earlier decline in storage-protein acetylation signals, reduced levels of bands containing GLB63 and Cupincin, and a slightly greater increase in total protein ubiquitination than controls. In vitro, N₂O₅ exposure of purified recombinant rice ABI5 caused only a slight electrophoretic shift, and its effect on ABI5 in seeds was not examined. BSA assays further showed that the N₂O₅ system induced stronger nitration and nitrosylation than the other reactive-species treatments tested. These findings suggest that N₂O₅-induced protein modifications in dry seeds, together with subsequent changes in protein modification and turnover during imbibition, may contribute to improved germination and early growth. However, the causal roles of individual modifications remain to be determined. N₂O₅-based seed treatment merits further evaluation for early-spring direct seeding of rice, including validation under field conditions.

## Supplementary data

The following supplementary data are available at JXB online.

Figure S1. Negligible or slight effects of O₃ gas exposure on rice seed germination.

Figure S2. Promotion of rice seedling shoot and root growth by N₂O₅ gas exposure.

Figure S3. Identification of GLB63 and Cupincin in the major approximately 50-kDa seed protein band.

Figure S4. Changes in the BSA protein band following exposure to N₂O₅, O₃, or NOₓ gas.

Table S1. MALDI-TOF MS analyses of BSA-derived tryptic peptides following treatment with N₂O₅, NOₓ , O₃, or HNO_3_.

## Acknowledgments

We would like to thank Masato Kisara of the Furukawa Agricultural Experiment Station in Miyagi Prefecture for providing the seeds of the rice (*Oryza sativa* japonica) cultivar Sasanishiki used in this study. This work was supported by Frontier Research in Duo (FRiD) at Tohoku University (Project 1904) to T.K., Sho.S and A.H.

## Author contributions

K.S., N.H., and A.H. conceived and designed the study. A.H. conducted the initial experiments. K.S. and N.H. performed most of the experiments. K.S. and A.H. wrote the manuscript. F.N., T.S., and E.M-S. performed LC–MS/MS-based nitroproteomic analyses with support from Ke.I. Ka.I. and T.N. independently verified the germination-promoting effect of plasma-generated N₂O₅ gas. Shi.S. performed MS/MS analyses to characterize in vitro protein modifications. Sho.S. and T.K. developed the plasma-based N₂O₅ gas generation system and optimized its operating conditions. All authors read and approved the final version of the manuscript.

## Ethics approval statement

All plant experiments described in this study were performed with relevant institutional, national and international guidelines and legislation.

## Data availability

The datasets generated and analyzed during this study are available from the corresponding author upon reasonable request.

